# Interpretable Antimicrobial Peptide Activity Prediction for E. Coli Using Contrastive Regression and Sparse Autoencoders

**DOI:** 10.64898/2026.12.15.774244

**Authors:** Kinjal Mondal, Yiwei Wang, Jeffery B. Klauda, Antonio Cardone

## Abstract

Antimicrobial resistance (resistance to traditional antibiotics) was estimated to cause 1.27 million deaths worldwide in 2019 [1]. Antimicrobial peptides (AMPs) are short peptides that have antimicrobial properties against a wide variety of pathogens offering a promising therapeutic solution. In recent years, Protein Language Models (PLMs) have been used extensively to study these antimicrobial peptides using two different techniques (i) generation of these AMPs and (ii) prediction of antimicrobial-peptide properties, such as classification of AMP vs non-AMP or regression of their Minimal Inhibitory Concentration (MIC). Generative approaches have centered on fine-tuning, contrastive learning, or reinforcement learning with PLMs such as ProtGPT2 and ProGen, while classification and regression models build increasingly complex architectures on top of PLMs such as ESM (Evolutionary Scale Modeling-a family of PLMs). The resulting complexity comes at a cost: these models are difficult to interpret and reveal little about the representations they actually learn. In this work, we refine a pretrained ESM model using contrastive regression, and design and train a multilayer perceptron (MLP) on top of the refined ESM embeddings to predict MIC. Next, we encode these refined embeddings into a high-dimensional sparse representation using a Sparse Autoencoder (SAE), and then interpret the resulting sparse features. We show that several of the SAE features can be interpreted based on the motifs of length 3, 4 or 5 present in these AMPs and based on the physicochemical descriptors of the sequences. These interpretations provide biological insight into what the contrastively refined ESM embeddings have learned.

## Introduction

Antimicrobial resistance (AMR) poses a grave threat to public health, with an estimated 1.27 million deaths worldwide attributable to bacterial AMR in 2019 [1]. A major factor driving this crisis is the inherent nature of conventional antibiotics; as small molecules with highly specific biological targets, they allow bacteria to readily acquire resistance through localized genetic mutations [2]. Antimicrobial peptides (AMPs) [3, 4] offer a promising alternative to traditional small-molecule therapies [5]. Typically 10 to 50 residues in length and carrying a net positive charge, AMPs exert their antimicrobial effects largely by disrupting bacterial cell membranes—a multi-target mechanism that makes it considerably harder for pathogens to evolve resistance.

However, the repertoire of naturally occurring AMPs remains sparse. Designing new peptides in vitro is notoriously difficult because the sequence space grows exponentially with peptide length, rendering brute-force experimental screening impractical. Furthermore, the lack of structural insights into how AMPs interact with cell membranes hinders rational drug design. To bridge this gap, computational paradigms—particularly recent breakthroughs in machine learning—have become vital tools for predicting peptide properties and generating novel AMP sequences [6, 7, 8].

At the forefront of this computational shift are protein language models (PLMs) [9, 10, 11, 12, 13]. Pre-trained on massive sequence databases, PLMs capture rich, high-dimensional representations of protein sequence space, implicitly learning key biological features. For instance, autoregressive models like ProGen [10] have demonstrated an ability to generate novel, functional proteins when fine-tuned on target families. Conversely, encoder-based architectures like ESM (Evolutionary Scale Modelling) [11, 12, 13] excel at contextual sequence embedding, providing powerful feature representations for downstream tasks such as structural and functional prediction.

A major task in the functional prediction of these AMPs is the accurate prediction of Minimal Inhibitory Concentration (MIC) which is the lowest concentration of an antimicrobial peptide that completely prevents the visible growth of a microorganism. The past two years have seen various novel architectures using PLMs for predicting the MIC of AMPs. Chung et al. developed an ensemble model to combine genomic, sequence-based and PLM features for the prediction of MIC across three different bacteria [14]. Cai. et al proposed end-to-end finetuning of PLMs for MIC regression [15] across three different bacteria. Bae et al. proposed combining ESM fine-tuned on peptide sequences with genomic features to predict the MIC for different target species [16]. Recently, Bin et al. developed a Graph Neural Network (GNN) based model combining geometric structural features with PLM embeddings for enhanced MIC prediction [17].

Despite the remarkable progress in the use of PLMs for the prediction of MICs in AMPs in the last couple of years, the process of AMP MIC prediction has remained largely a black box. These models have very sophisticated deep architectures like full end-to-end finetuning with PLMs and/or adding structural, genomic or sequence features built on top of PLMs, which are already very hard to interpret. Therefore, these complex architectures offer little to no insight into the actual biological representations that the models truly learn about the sequences while trying to predict MIC. This opacity is a significant barrier in the overall context of peptide design, where understanding the internal basis of a model’s predictions is essential not only for scientific trust but also for guiding rational downstream optimization.

To address these challenges, we present a simple interpretable model to predict MICs while giving insights into the actual representations learned by the model. First, we start by refining the ESM representations of proteins to better represent AMPs during joint contrastive regression learning [18] and masked language modeling loss [19]. During this training process, we use a Multi-Layer-Perceptron (MLP) to probe the representations for MIC prediction, selecting the feature representation with the best prediction performance alongside the MLP as our MIC predictor.

Once we have used our MLP probe to determine the best representations for AMPs and thereby developed a useful and simple MIC predictor, we proceed to interpret the actual representations learned through the contrastive regression training. To do this, we apply Sparse Autoencoders (SAEs), an explainable artificial intelligence (XAI) technique developed to decompose the internal representations of large language and protein language models into human-readable components [20, 21, 22, 23]. The principle behind this is training an end-to-end autoencoder for embedding reconstruction with a strict sparsity penalty on an intermediate activation layer. This causes the dense PLM features to be un-mixed and projected into thousands of sparse, “monosemantic” directions. Finally, we train surrogate interpretable models to biologically interpret the various monosemantic directions of our contrastively-refined ESM embeddings. We find that several of the SAE features can be explained by short motifs or by physicochemical descriptors of the sequence. These explanations provide biological insight into what the contrastively refined ESM embeddings have learned.

## Methods and Materials

### Datasets

*Escherichia coli* MIC measurements were compiled on 29 July 2026 from three public antimicrobial peptide repositories: DBAASP [24] (19,266 records, 16,450 unique sequences, 135,487 activity entries), dbAMP 3.0 [25] (35,600 records), and DRAMP 4.0 [26] (20,666 usable records across eight different downloadable excel files). Free-text entries in dbAMP and DRAMP were segmented into organism-scoped entries to isolate *E. coli* data and prevent cross-organism misattribution, retaining strain designations per measurement.

Endpoints were restricted strictly to MIC values—excluding alternative endpoints like EC_50_, IC_50_, MBC, MBIC, LD_50_, LC_50_, GI_50_, CC_50_, MIC_50_, MIC_90_, and MIC_99_—and 4,395 entries lacking concentrations were discarded. Concentrations were standardized and converted to micromoles per liter (*μ*mol*/*L) using sequence-derived molecular masses, discarding 32 records with unresolvable or missing units. Sequences were restricted to the 20 canonical L-amino acids without case normalization to preserve case-encoded D-amino acid designations, excluding 7,367 non-standard, D-amino acid, or stapled peptides.

Parsing yielded 35,323 valid measurements (18,363 DBAASP; 12,126 dbAMP; 4,834 DRAMP) spanning 10,415 unique sequences. Because the three repositories index overlapping primary literature, the same experiment is frequently recorded more than once; the 35,323 rows reduce to 15,898 distinct (sequence, MIC value) pairs. We therefore assigned each pair a replicate weight equal to the largest number of times it was reported within any single repository, so that a record indexed by all three databases contributes once while true replicates within one database contribute separately. For example, a sequence–MIC pair reported twice in one repository and once in another receives a weight of 2. This yields 21,724 weighted observations, a mean of 2.09 per sequence (median 1; 54.7% of sequences have a single weighted observation). Replicate MIC values were then combined per sequence by a weighted geometric mean, which is the appropriate average because MIC is measured on a two-fold dilution series and is therefore uniform in log space.

Two dataset variants were generated:

- **Censored Dataset (***N* = 7,222): Retains only sequences with exact numeric observations, excluding any sequence touched by inequalities (*n* = 2,625) or ranges (*n* = 640).
- **Uncensored Dataset (***N* = 10,415): Retains all unique sequences, replacing inequalities with stated bounds (e.g., *>* 128 *μ*g*/*mL *→*128 *μ*g*/*mL) and collapsing ranges to arithmetic means.

Aggregated MIC values were transformed to pMIC =*−* log_10_(MIC in *μ*mol*/*L), so that a higher pMIC denotes a more potent peptide, and min–max scaled to [0, 1]:

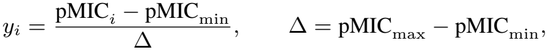

where pMIC_min_ and pMIC_max_ are the smallest and largest pMIC values in the dataset. The scaled value *y*_*i*_ is the regression target of sequence *i* throughout this work; the scaling parameters were stored so that predictions can be transformed back to MIC exactly. Sequences were shuffled under a fixed seed and split at the sequence level into training, validation, and test sets (approximate 80 : 10 : 10 ratio, training truncated to multiples of 64), yielding 5,760/731/731 sequences for the censored dataset and 8,320/1,047/1,048 for the uncensored dataset.

### Sequence Representation, Contrastive Regression, and Joint Language Modeling for MIC prediction

Let 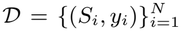 denote a dataset containing *N* antimicrobial peptide sequences, where each sequence *S*_*i*_ consists of standard amino acid residues from an alphabet *A* , and *y*_*i*_ ∈ [0, 1] is the scaled pMIC of *S*_*i*_ defined in Datasets. Each sequence *S*_*i*_ is processed by a pretrained protein language model, either ESM-2 [12] or ESM Cambrian (ESMC) [13], to extract a dense, multi-dimensional hidden representation vector **h**_*i*_ ∈ ℝ^*d*^ corresponding to the [CLS] token embedding. The model prepends this special token to every sequence and uses its final-layer representation as a fixed-length summary of the peptide:

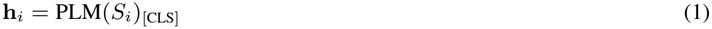

To enable direct continuous target regression, a Multi-Layer Perceptron (MLP) head is placed on top of the extracted sequence representation to predict target potency:

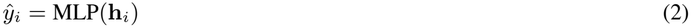

This MLP predictor head is trained separately using a Mean Squared Error (MSE) loss:

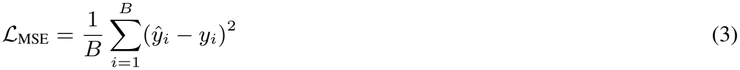

To realign the latent geometry of the ESMC embeddings with the target regression objective, we refine the representations using a Rank-N-Contrast (RNC) framework [18]. Given a mini-batch of size *B*, an anchor sequence *i* with embedding vector **h**_*i*_, the set of comparison targets *P*_*i*_ consists of all other samples in the mini-batch:

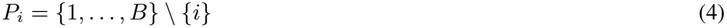

For each comparison sample *j ∈ P*_*i*_, the set of regression negatives *N*_*i,j*_ consists of all other batch samples *k* (excluding anchor *i* and comparison sample *j*) whose distance in label space relative to the anchor is greater than or equal to |*y*_*i*_ *− y*_*j*_ |:

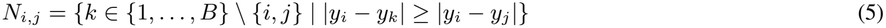

The continuous contrastive regression loss [18] for the mini-batch is defined as:

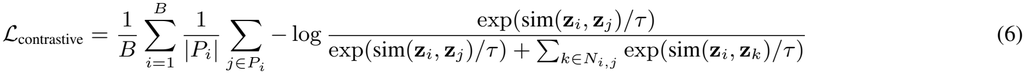

where sim 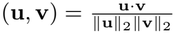 denotes cosine similarity and *τ >* 0 is a scalar temperature hyperparameter.

Contrastive regression alone constrains only the *relative* geometry of the embeddings: it asks that peptides with similar MIC lie closer together than peptides with dissimilar MIC, and says nothing about whether the embeddings still describe plausible protein sequences. Optimized on its own, the encoder is therefore free to discard sequence information that is irrelevant to the ranking objective, which risks degrading the general-purpose representation the pretrained model provides. To prevent this catastrophic forgetting and maintain sequence grammar and biological plausibility during representation alignment, a Masked Language Modeling (MLM) [19] objective is optimized jointly with the contrastive loss on the backbone network. The MLM term requires that the backbone continue to predict residues hidden from it, so the refined encoder must retain enough of the sequence grammar to reconstruct the peptide while reorganizing its latent space to reflect MIC differences. A subset of residues *M* in sequence *S*_*i*_ is replaced with a [MASK] token to yield a corrupted sequence 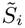, evaluated via cross-entropy:

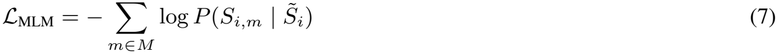

The core representation backbone is optimized using a joint objective function that combines target contrastive regression with sequence modeling regularization:

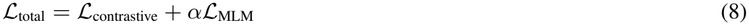

where *α ≥* 0 is a weighting hyperparameter balancing latent spatial metric alignment with token-level sequence distribution learning. Downstream MIC prediction is evaluated with three metrics. Let *y*_*i*_ be the scaled pMIC of sequence *i, ŷ*_*i*_ the prediction, 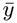and 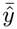 their means, and *n* the number of sequences.

1. The **coefficient of determination** *R*^2^, the fraction of label variance the model accounts for:

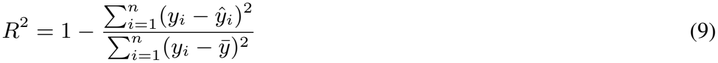
2. The **Pearson correlation coefficient** (PCC), which measures how well predictions rank peptides irrespective of scale or offset:

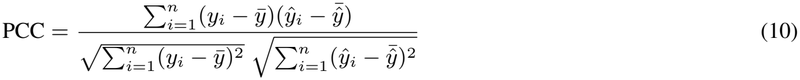
3. The **root mean squared error** (RMSE), the typical prediction error in the units of the target:

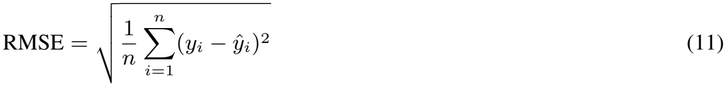

### Projecting Contrastively-Refined ESM embeddings into Sparse Latent Space with Sparse Autoencoders

In summary, the SAE takes as input the refined `[CLS]` embedding *x* of a peptide (*d* = 960 for ESMC-300M [13]) and is trained to reproduce that same embedding at its output, 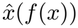, while passing it through a wide, sparse layer of *M* features *f* (*x*). The output 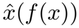 is the reconstructed embedding. Here *M* is the total number of latent features in the SAE. The integer index *j* ∈ {1, … , *M*} identifies one feature, and *f*_*j*_ (*x*) is that feature’s activation for peptide *x*. After training, only the encoder is used; these feature activations are the quantities we interpret in the rest of this work.

We trained the SAEs with the `sae_lens` package (v6.39.0), which provides the JumpReLU architecture and its training loop. SAEs decompose an embedding *x* ∈ ℝ^*d*^ into *M* learned feature activations *f* (*x*) ∈ ℝ^*M*^ and reconstruct the embedding from them:

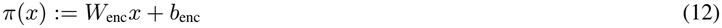

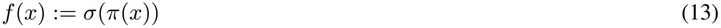

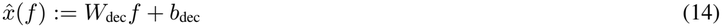

where *π*(*x*) ∈ℝ^*M*^ denotes the encoder pre-activations, *W*_enc_ ∈ℝ^*M×d*^ and *W*_dec_ ∈ℝ^*d×M*^ are weight matrices, *b*_enc_ ∈ℝ^*M*^ and *b*_dec_ ∈ℝ^*d*^ are bias vectors, and *σ* is an element-wise activation function. *W*_enc_, *W*_dec_, *b*_enc_ and *b*_dec_ are the fitted parameters, learned during SAE training.

In this manuscript, we use the JumpReLU activation function [27]. This introduces a positive threshold parameter vector 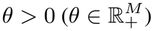. The JumpReLU activation function is defined as [27]:

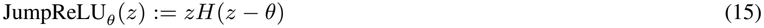

where *H* is the Heaviside step function (*H*(*y*) = 1 when *y >* 0, and 0 when *y <* 0).

For each individual feature *i ∈* {1, … , *M*}, the element-wise feature activation *f*_*i*_(*x*) is computed as:

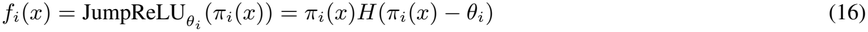

Pre-activation values *π*_*i*_(*x*) below threshold *θ*_*i*_ are set to zero, while pre-activations exceeding *θ*_*i*_ remain identity values.

JumpReLU SAEs are trained directly using a weighted sum of an *L*_2_ reconstruction error term and an *L*_0_ sparsity penalty:

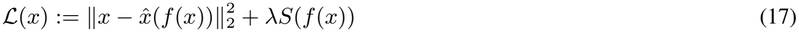

where *S*(*f* (*x*)) = *∥f* (*x*)*∥*_0_ is the *L*_0_ norm counting non-zero active features:

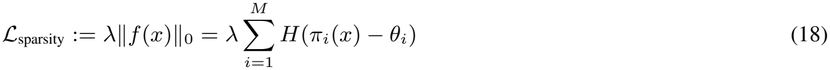

Because both *H*(*z − θ*) and JumpReLU_*θ*_ (*z*) are piecewise-constant, standard partial derivatives with respect to threshold *θ* are zero almost everywhere 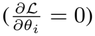.

To enable standard backpropagation, Straight-Through Estimators (STEs) use surrogate pseudo-derivatives 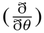:

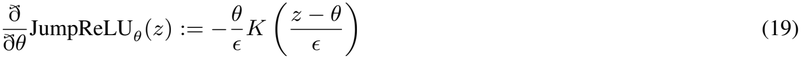

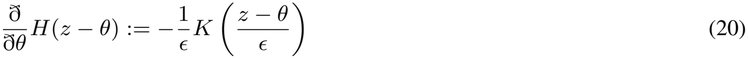

where *K* is a kernel function (such as a rectangular window) and *ϵ >* 0 is a kernel bandwidth. This provides gradients to update threshold *θ*_*i*_ whenever pre-activations *π*_*i*_(*x*) land within an *ϵ*-margin around *θ*_*i*_.

We train, validate and test our SAE’s using the training, validation, and test split we discussed in the Dataset section.

### Interpreting SAE features with surrogate regression models

An SAE feature has no biological meaning by itself: it is a number assigned to every peptide, called the feature’s *activation*. The activation is zero when the feature is switched off for that peptide and positive when it is switched on, and a larger value means a stronger response. To interpret a feature, we fit simple, readable regression models, which we call *surrogate regression models*, that predict the feature’s activation from the peptide sequence alone. The regression model here is simply a rule that turns measurable properties of an object into a predicted number; here the object is a peptide and the number is the activation of one SAE feature. We call these models surrogates because they stand in for the SAE: the SAE itself is too complex to interpret directly, but a simple model can be designed to be more human interpretable. If such a model predicts the activation accurately on peptides it was not fitted on, its parameters describe the feature response based on motifs and sequence descriptors.

#### Regression task

For each SAE feature *j* we fit a separate set of surrogate regression models, each of which is a function *g*_*j*_ from a peptide sequence to a predicted activation:

- **Input:** the amino acid sequence *S*_*i*_ of peptide *i*, represented either by the *k*-mers it contains or by 37 descriptors (below).
- **Output:** the predicted activation *â*_*j,i*_ = *g*_*j*_ (*S*_*i*_) of feature *j*.
- **Target:** the actual activation *a*_*j,i*_ = *f*_*j*_ (*x*_*i*_), obtained by passing the refined embedding *x*_*i*_ of *S*_*i*_ through the trained encoder.
- **Data:** the models are fitted on the pairs *{* (*S*_*i*_, *a*_*j,i*_)} of the training and validation sequences and evaluated on the test sequences (Datasets). Below, “training sequences” means the training and validation sequences together.

In other words, a surrogate regression model is shown a peptide and asked to guess how strongly feature *j* responds to it. It learns from the training peptides, for which the true answer is known, and is then tested on peptides it has never seen. The surrogate regression models are fitted to SAE feature activations, not to MIC; only after identifying motifs or descriptors associated with each feature do we compare its activation with MIC. We keep these steps separate because MIC was already the target of the MLP predictor. We use two types of surrogate regression models, one based on short motifs and one based on whole-peptide descriptors, and combine them in an ensemble.

#### Motif surrogate regression model

We estimate the activation of feature *j* from consecutive amino acid segments in a peptide. A segment of length *k* is called a *k*-mer or motif. We carry out the following procedure separately for *k ∈* {3, 4, 5}. These lengths were chosen because our previous study identified 4-mers as important for helical separation in antimicrobial peptides [28].

1. **List the motifs:** We extract all distinct motifs of length *k* present in the training and validation sequences. For example, the peptide GAFGNLLKGVAKKAGLKILSIAQCKLSGTC has 28 overlapping segments of length 3, beginning with `GAF`, `AFG`, and `FGN`, and ending with `GTC`. These are overlapping sequence positions; the set of distinct motifs can be smaller if a motif repeats. Repeated occurrences of the same motif within a peptide are counted once. We retain motifs present in at least five distinct training and validation sequences. For a peptide shorter than *k*, the implemented procedure uses the entire peptide as its sole segment; the same rule is applied to test peptides.
2. **Calculate the baseline and enrichment scores:** The baseline *ā*_*j*_ is the average activation of feature *j* over all training and validation sequences. For each retained motif *m*, we calculate the average activation among sequences containing that motif and subtract the baseline:

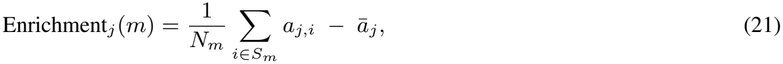

where *S*_*m*_ is the set of training and validation sequences containing *m*, and *N*_*m*_ is the number of those sequences. Therefore, an enrichment score measures how much higher or lower the feature’s average activation is in peptides containing the motif. A positive score indicates higher activation, a negative score indicates lower activation, and a score near zero indicates little difference from the baseline. For example, a score of +2 for `AKK` means that peptides containing `AKK` have an average activation two units above the baseline. These scores describe motif–activation associations in the training and validation data. Each score is calculated once for a given feature and motif and stays fixed when test sequences are examined.
3. **Select motifs in each test sequence:** For each sequence *S* in the test partition, we extract all distinct motifs of length *k* in that sequence and look up their enrichment scores. Among motifs in that sequence with an available score, we select the eight with the largest absolute enrichment scores |Enrichment_*j*_ (*m*) | , or all available motifs if fewer than eight are present. A large absolute enrichment score indicates a strong association with either higher or lower activation. We make this selection independently for every test sequence, so the selected motifs can differ between sequences. Motifs without a score from the training and validation sequences do not contribute.
4. **Calculate the predicted activation:** For each test sequence *S*, let *T*_*j,k*_(*S*) denote the motifs selected from that sequence. We add their signed enrichment scores, divide by the number selected, and add this average adjustment to the baseline to predict the activation:

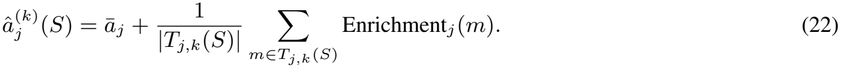

Positive scores increase the prediction and negative scores decrease it. If no motif has an available score, the prediction is the baseline *ā*_*j*_. The baseline and scores are calculated entirely from the training and validation sequences; the test sequence determines which scores enter the calculation.

#### Physicochemical surrogate regression model

This model predicts the activation of feature *j* from descriptors of the whole peptide, such as its length, charge and hydrophobicity, rather than from specific motifs.

- **Input representation:** a vector of 37 descriptors of *S*_*i*_: the logarithm of sequence length, log(length + 1); the mean Kyte–Doolittle hydropathy; the hydrophobic moment at 100° (*α*-helix) and 180° (*β*-sheet); the net charge per residue; and the fractions of 12 amino acid groups and of each of the 20 standard amino acids. Each descriptor is standardized (*Z*-score) using the training sequences, giving the matrix **X**: its mean is subtracted and the result divided by its standard deviation, so that descriptors measured in different units (such as length and charge) are on a common scale.
- **Model:** a linear regression, 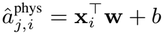, where **x**_*i*_ is the row of **X** for sequence *i* and **w** and *b* are the fitting parameters for feature *j*. In words, each descriptor *q* receives a weight *w*_*j,q*_ , the *q*th component of **w** for feature *j*, and the predicted activation is the weighted sum of the peptide’s descriptors plus a constant *b*.
- **Training objective:** ridge regression, which minimizes the squared prediction error plus an *L*_2_ penalty that keeps the weights small and stable when descriptors are correlated. Without the penalty, two descriptors that carry overlapping information, such as net charge and the fraction of arginine, could receive large weights of opposite sign that cancel out and can be hard to interpret:

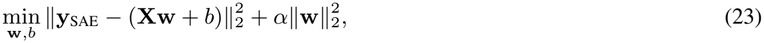

where **w** and *b* are the fitted parameters, **y**_SAE_ is the vector of actual activations *a*_*j,i*_ of feature *j* over the training sequences, and *α* = 10.0. Because the descriptors are standardized, each weight *w*_*j,q*_ is the change in activation per standard deviation of descriptor *q*, so weights can be compared across descriptors.

#### Ensemble surrogate regression model

The final prediction for feature *j* is the equally weighted mean of the four surrogate predictions, from the three motif models (*k* = 3, 4, 5) and the physicochemical model. Averaging combines the two kinds of explanation, local motifs and whole-peptide descriptors, because a feature may respond to either or both. How well it reproduces the actual activations on the test sequences is the feature’s explainability *ρ*_*j*_ , defined below.

#### Choosing the sparse autoencoder

We trained many SAEs with different hyperparameters (Results) and had to choose one. Since our goal is to explain MIC, we want an SAE with many features that are related to MIC and that the surrogate regression models can explain. Two per-feature quantities measure this:

1. **Explainability** *ρ*_*j*_ : how well the surrogate regression models predict feature *j*. It is the Pearson correlation, on the test sequences, between the ensemble surrogate prediction and the actual activation of feature *j*.
2. **MIC correlation** *r*_*j*_ : how closely feature *j* tracks antimicrobial activity. It is the Pearson correlation, on the test sequences, between the activation of feature *j* and log_10_(MIC). A negative *r*_*j*_ means the feature is more active in more potent peptides.

Most features are unrelated to MIC, and including them would dilute any summary. We therefore call a feature *MIC-gated* if | *r*_*j*_ | ≥0.30, that is, if its activation is at least moderately correlated with MIC, and summarize each SAE over its MIC-gated features only. For a given SAE, let *G* = *{j ∈* {1, … , *M*} : |*r*_*j*_ | *≥* 0.30} be the set of its MIC-gated feature indices. We compare SAEs using three scores:

1. **Gated fraction** |*G* | */M* : the number of MIC-gated SAE features divided by the total number of SAE features *M*. Each feature counts once, regardless of how many peptide sequences activate it. For the selected SAE in Results, this fraction is 208*/*7,680, or approximately 2.7%.
2. **Median explainability** median_*j∈G*_ *ρ*_*j*_ : the median surrogate-model explainability across the MIC-gated features of that SAE.
3. **Median absolute MIC correlation** median_*j∈G*_ |*r*_*j*_ |: for each MIC-gated feature, we take the absolute value of its correlation with log_10_(MIC) and then find the median. This measures the typical strength of MIC association, regardless of whether activation rises or falls with MIC.

We retain the top-scoring SAEs on the gated fraction and median explainability (the Pareto front). Among them, we keep those with a median absolute MIC correlation of at least 0.50 and select the SAE with the largest gated fraction.

### Pooling motif and physicochemical associations

After interpreting individual SAE features, we know how each feature’s activation correlates with MIC and which motifs and whole-peptide descriptors are associated with that activation. We then pool these feature-level findings across the MIC-gated features to compare the motifs and descriptors that recur in peptides with lower versus higher MIC. Together, the pooled results give an overall estimate of the biochemical patterns revealed by our refined ESM encoder, SAE, and surrogate regression models, which we can compare with known AMP biochemistry.

#### Motifs

We use the MIC-gated feature set *G*, activations *a*_*j,i*_, and motif enrichments Enrichment_*j*_ (*m*) defined above. For pooling, 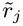is the Pearson correlation between *a*_*j,i*_ and log_10_(MIC_*i*_) over the training and validation sequences. Therefore, 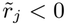 means feature *j* tends to activate more on lower-MIC, more potent peptides. For motifs of length *k ∈* {3, 4, 5}, let 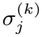 be the standard deviation of feature *j*’s length-*k* motif enrichments that meet the five-sequence occurrence threshold defined for the motif surrogate model above. Dividing by 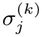 puts enrichments from different features on a common scale. The pooled score for motif *m* is

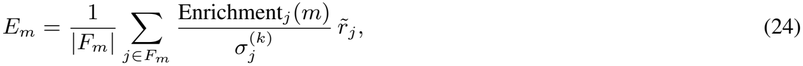

where *F*_*m*_ *⊆ G* contains the gated features for which *m* is retained. Motif *m* is retained for feature *j* if (i) the test-set correlation 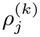between the length-*k* motif surrogate prediction and the observed activation of feature *j* is at least 0.20, (ii) |Enrichment_*j*_ 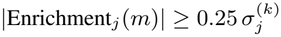, and (iii) its enrichment is at least as extreme as the 25th most positively or 25th most negatively enriched eligible *k*-mer of feature *j*. Every motif tied at either 25th-score boundary is retained, so a tail can contain more than 25 motifs.

The contribution of feature *j* to Eq. (24) has the sign of Enrichment_*j*_ 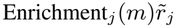 , because 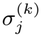 is positive. A positive contribution occurs when a motif activates a feature (Enrichment_*j*_ (*m*) *>* 0) whose higher activation is associated with higher MIC 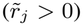. It also occurs when a motif deactivates a feature (Enrichment_*j*_ (*m*) *<* 0) whose higher activation is associated with lower MIC 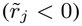. The opposite pairings give negative contributions: activating a feature associated with lower MIC, or deactivating one associated with higher MIC. Therefore *E*_*m*_ *>* 0 indicates an overall association with higher MIC, whereas *E*_*m*_ *<* 0 indicates an overall association with lower MIC.

#### Motif chemistry

We calculate physicochemical descriptors for each motif retained in the preceding Motifs paragraph. We then compare motifs associated with lower MIC (*E*_*m*_ *<* 0, denoted *↓*) and higher MIC (*E*_*m*_ *>* 0, denoted*↑*). For each descriptor *q* calculated from these motifs, the standardized difference between these groups is Cohen’s *d*_*q*_ :

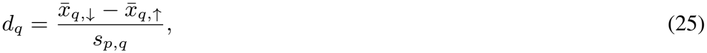

where 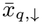 and 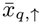 are the group means of descriptor *q*, and *s*_*p,q*_ is its pooled standard deviation:

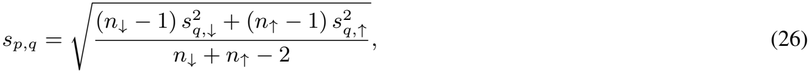

Here *n*_*↓*_ and *n*_*↑*_ are the numbers of motifs, and 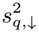 and 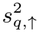 are the sample variances of descriptor *q* in the two groups. We pool motifs of all three lengths; *d*_*q*_ *>* 0 means that descriptor *q* is higher among motifs associated with lower MIC, whereas *d*_*q*_ *<* 0 means it is higher among motifs associated with higher MIC. A larger |*d*_*q*_| indicates a more pronounced difference between the groups, while a value near zero indicates little difference.

#### Physicochemical descriptors

At the whole-peptide level, we pool the descriptor weights from the physicochemical surrogate already fitted for each gated SAE feature as part of the ensemble (Eq. (23), *α* = 10.0). Let *w*_*j,q*_ be its fitted coefficient for descriptor *q* and feature *j*. Since the model predicts raw feature activation, we divide *w*_*j,q*_ by the standard deviation *σ*_*a,j*_ of feature *j*’s activation over the training and validation sequences. This puts coefficients from different SAE features on a common activation scale without fitting another model. Let *σ*_*y*_ be the standard deviation of the scaled pMIC values *y*_*i*_ over those sequences. The pooled physicochemical descriptor score is

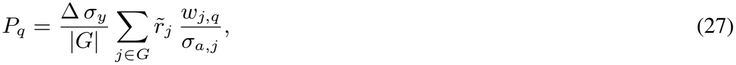

All 208 MIC-gated features have fitted descriptor models, so the average is over *G*. Here Δ = 7.408 is the pMIC range defined in Datasets and *σ*_*y*_ = 0.1061. A positive contribution to *P*_*q*_ occurs when a higher value of descriptor *q* increases the activation of a feature that is more active in peptides with higher MIC 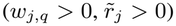. It also occurs when a higher descriptor value decreases the activation of a feature that is more active in peptides with lower MIC 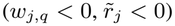. Therefore, *P*_*q*_ *>* 0 means that higher values of descriptor *q* are associated overall with higher MIC. Similarly, *P*_*q*_ *<* 0 means that higher values of descriptor *q* are associated overall with lower MIC.

## Results

### MIC prediction results with ESM baseline models

We begin our study by evaluating several baseline ESM models of different sizes on the uncensored and censored datasets described in Datasets subsection in Methods. Specifically, we choose ESM2 [12] models across four sizes (8M, 35M, 150M, and 650M) and ESMC [13] models across two sizes (300M and 600M). For our baseline architecture, we extract the CLS token embeddings of the sequences from ESM, freeze all ESM layers, and train an MLP on top of the frozen embeddings. Performance is evaluated using *R*^2^, PCC and RMSE, as defined in Methods.

The results for all the frozen ESM models with a trainable MLP on top are presented in Table 2. From these results, we observe that the *R*^2^ and PCC values for the uncensored dataset are generally higher than those for the censored dataset across all models, with the exception of ESMC-600M. We also note that the RMSE of the censored data is counterintuitively lower than that of the uncensored data. This is primarily because the uncensored dataset spans a larger range of values. Given the higher generalizability and larger scale of the uncensored dataset, we restrict all subsequent experiments and models to the uncensored data.

**Table 1:** The 34 distinct whole-sequence descriptors for GAFGNLLKGVAKKAGLKILSIAQCKLSGTC (30 residues), the peptide used in the motif example above. Values are shown before training-and-validation standardization. Fraction values give the number of residues in the indicated group divided by 30; groups can overlap. The fitted regression used 37 columns; the three additional C, G, and P group fractions duplicate the corresponding amino acid fractions and are omitted from this display. Because those duplicate columns were retained during fitting, their individual ridge coefficients should not be interpreted as independent residue effects. Hydrophobic moments use the Kyte–Doolittle scale.

| Bulk or group descriptor | Value | Amino acid fraction | Value |
|---|---|---|---|
| Log sequence length | log(31) = 3.434 | Alanine (A) | 4/30 |
| Mean Kyte–Doolittle hydropathy | 0.547 | Cysteine (C) | 2/30 |
| Hydrophobic moment, helix (100°) | 0.608 | Aspartate (D) | 0/30 |
| Hydrophobic moment, sheet (180°) | 0.860 | Glutamate (E) | 0/30 |
| Net charge per residue | +5/30 = 0.167 | Phenylalanine (F) | 1/30 |
| Acidic group (D/E) fraction | 0/30 | Glycine (G) | 5/30 |
| Basic group (K/R/H) fraction | 5/30 | Histidine (H) | 0/30 |
| Charged group (D/E/K/R/H) fraction | 5/30 | Isoleucine (I) | 2/30 |
| Polar group (S/T/N/Q) fraction | 5/30 | Lysine (K) | 5/30 |
| Aliphatic group (A/V/L/I/M) fraction | 12/30 | Leucine (L) | 5/30 |
| Aromatic group (F/W/Y) fraction | 1/30 | Methionine (M) | 0/30 |
| A/G/S/T group fraction | 12/30 | Asparagine (N) | 1/30 |
| A/G/S group fraction | 11/30 | Proline (P) | 0/30 |
| Sulfur-containing group (C/M) fraction | 2/30 | Glutamine (Q) | 1/30 |
|  |  | Arginine (R) | 0/30 |
|  |  | Serine (S) | 2/30 |
|  |  | Threonine (T) | 1/30 |
|  |  | Valine (V) | 1/30 |
|  |  | Tryptophan (W) | 0/30 |
|  |  | Tyrosine (Y) | 0/30 |

**Table 2:** Model evaluation results for frozen ESM models. Results report *R*^2^, PCC, and RMSE for the uncensored and censored datasets.

| **Model** | **Dim** | **R<sup>2</sup>** |  | **PCC** |  | **RMSE** |  |
|  |  | **Uncensored** | **Censored** | **Uncensored** | **Censored** | **Uncensored** | **Censored** |
|---|---|---|---|---|---|---|---|
| ESM2-8M | 320 | 0.5376 | 0.5068 | 0.7338 | 0.7232 | 0.5449 | 0.5247 |
| ESM2-35M | 480 | 0.5236 | 0.4819 | 0.7251 | 0.7008 | 0.5532 | 0.5378 |
| ESM2-150M | 640 | 0.5240 | 0.4961 | 0.7263 | 0.7149 | 0.5529 | 0.5303 |
| ESM2-650M | 1280 | 0.5047 | 0.4952 | 0.7143 | 0.7137 | 0.5640 | 0.5307 |
| ESMC-300M | 960 | 0.5121 | 0.4685 | 0.7197 | 0.7026 | 0.5598 | 0.5447 |
| ESMC-600M | 1152 | 0.5064 | 0.5215 | 0.7154 | 0.7295 | 0.5631 | 0.5168 |

Next, we fully fine-tune various ESM models by unfreezing all layers, following Cai et al. [15], and attach an MLP trained with downstream MSE loss. As shown in Table 3, full fine-tuning yields superior performance compared to using frozen encoders, with ESM2-650M attaining the highest accuracy. This serves as our second baseline.

**Table 3:**
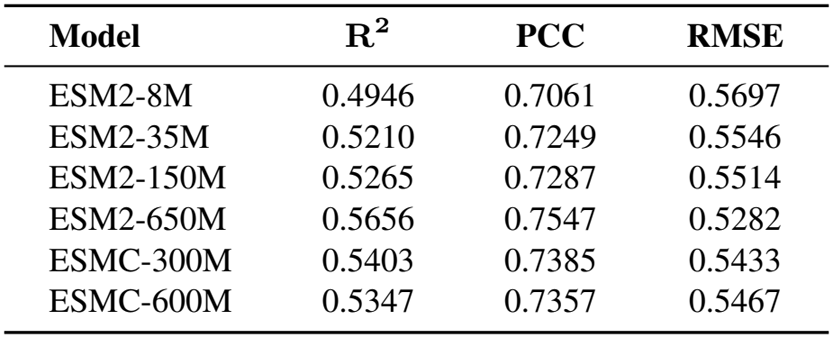
Model evaluation results for fully fine-tuned ESM models. Results report *R*^2^, PCC, and RMSE on the uncensored dataset, following the methodology of Cai et al. [15].

| **Model** | **R<sup>2</sup>** | **PCC** | **RMSE** |
|---|---|---|---|
| ESM2-8M | 0.4946 | 0.7061 | 0.5697 |
| ESM2-35M | 0.5210 | 0.7249 | 0.5546 |
| ESM2-150M | 0.5265 | 0.7287 | 0.5514 |
| ESM2-650M | 0.5656 | 0.7547 | 0.5282 |
| ESMC-300M | 0.5403 | 0.7385 | 0.5433 |
| ESMC-600M | 0.5347 | 0.7357 | 0.5467 |

### MIC prediction results with Contrastive Regression on ESM with Masked Language Modeling

Having established baselines on the uncensored dataset using frozen ESM embeddings and end-to-end fine-tuned models, we evaluate our primary contribution: a unified framework combining contrastive regression with Masked Language Modeling (MLM). Using the ESM-2 and ESMC encoder families, we conducted a hyperparameter sweep over the loss weighting factor (*α∈* {0, 0.1, 0.2, 0.3}), contrastive temperature (*τ∈* {1, 2, 4}), and learning rate (*η ∈{* 10^*−*5^, 5 *×*10^*−*5^, 10^*−*4^}), totaling 216 experimental runs (6*×* 4 *×*3 *×*3). The setting *α* = 0 isolates the effect of contrastive pre-training without MLM joint optimization.

Following pre-training, the downstream MIC prediction model is trained in a separate stage. Specifically, we select the encoder checkpoint achieving the lowest validation loss during contrastive pre-training and train a multi-layer perceptron (MLP) head on the refined embeddings, as detailed in the Methods section.

Table 4 summarizes the performance of the downstream MLP probe across encoder configurations. The left side reports the top performance (ranked by *R*^2^) across all scanned hyperparameters for each encoder, while the right side displays the corresponding results without MLM support (*α* = 0). Contrastive training with MLM joint optimization yields the strongest overall predictive accuracy, achieving a peak *R*^2^ of 0.6318 (ESMC-300M), outperforming contrastive training without MLM (*R*^2^ = 0.6193 for ESM2-650M). Furthermore, this approach substantially improves upon both frozen ESM embeddings with an MLP head (*R*^2^ = 0.5376 for ESM2-8M; Table 2) and full end-to-end fine-tuning (*R*^2^ = 0.5656 for ESM2-650M; Table 3).

**Table 4:** Rank-N-Contrast based MIC prediction across six different encoders. Each encoder is swept over a 36-point grid of the auxiliary MLM weight *α*, contrastive temperature *τ* and learning rate *η*; the minimum-validation-loss checkpoint is frozen and a downstream MLP probe is trained to predict MIC. Full grid gives the best of all 36 configurations while *α* = 0 the best of the nine without the auxiliary MLM term. Best encoder is shown in bold.

|  | Full grid (best over all *α*) |  |  |  |  |  | No auxiliary MLM (*α* = 0) |  |  |  |  |
| Encoder | *α* | *τ* | *η* | *R*<sup>2</sup> | PCC | RMSE | *τ* | *η* | *R*<sup>2</sup> | PCC | RMSE |
|---|---|---|---|---|---|---|---|---|---|---|---|
| ESM2-8M | 0.1 | 1.0 | 1×10<sup>−4</sup> | 0.5839 | 0.7665 | 0.5170 | 1.0 | 1×10<sup>−4</sup> | 0.5766 | 0.7621 | 0.5215 |
| ESM2-35M | 0.1 | 1.0 | 1×10<sup>−4</sup> | 0.5930 | 0.7727 | 0.5113 | 1.0 | 1×10<sup>−4</sup> | 0.5893 | 0.7696 | 0.5136 |
| ESM2-150M | 0.1 | 2.0 | 1×10<sup>−4</sup> | 0.6022 | 0.7764 | 0.5055 | 2.0 | 1×10<sup>−4</sup> | 0.5940 | 0.7740 | 0.5107 |
| ESM2-650M | 0.0 | 1.0 | 1×10<sup>−4</sup> | 0.6193 | 0.7915 | 0.4945 | 1.0 | 1×10<sup>−4</sup> | 0.6193 | 0.7915 | 0.4945 |
| **ESMC-300M** | **0.1** | 1.0 | 1×10<sup>−4</sup> | **0.6318** | 0.7979 | 0.4863 | 1.0 | 1×10<sup>−4</sup> | 0.6121 | 0.7853 | 0.4992 |
| ESMC-600M | 0.2 | 1.0 | 5×10<sup>−5</sup> | 0.6283 | 0.7935 | 0.4886 | 1.0 | 1×10<sup>−4</sup> | 0.5920 | 0.7710 | 0.5119 |

Figure 2 compares measured and predicted MIC values for the selected ESMC-300M model. The predictions broadly follow the identity line, although deviations are more pronounced at the extremes of the measured MIC range.

**Figure 1:**
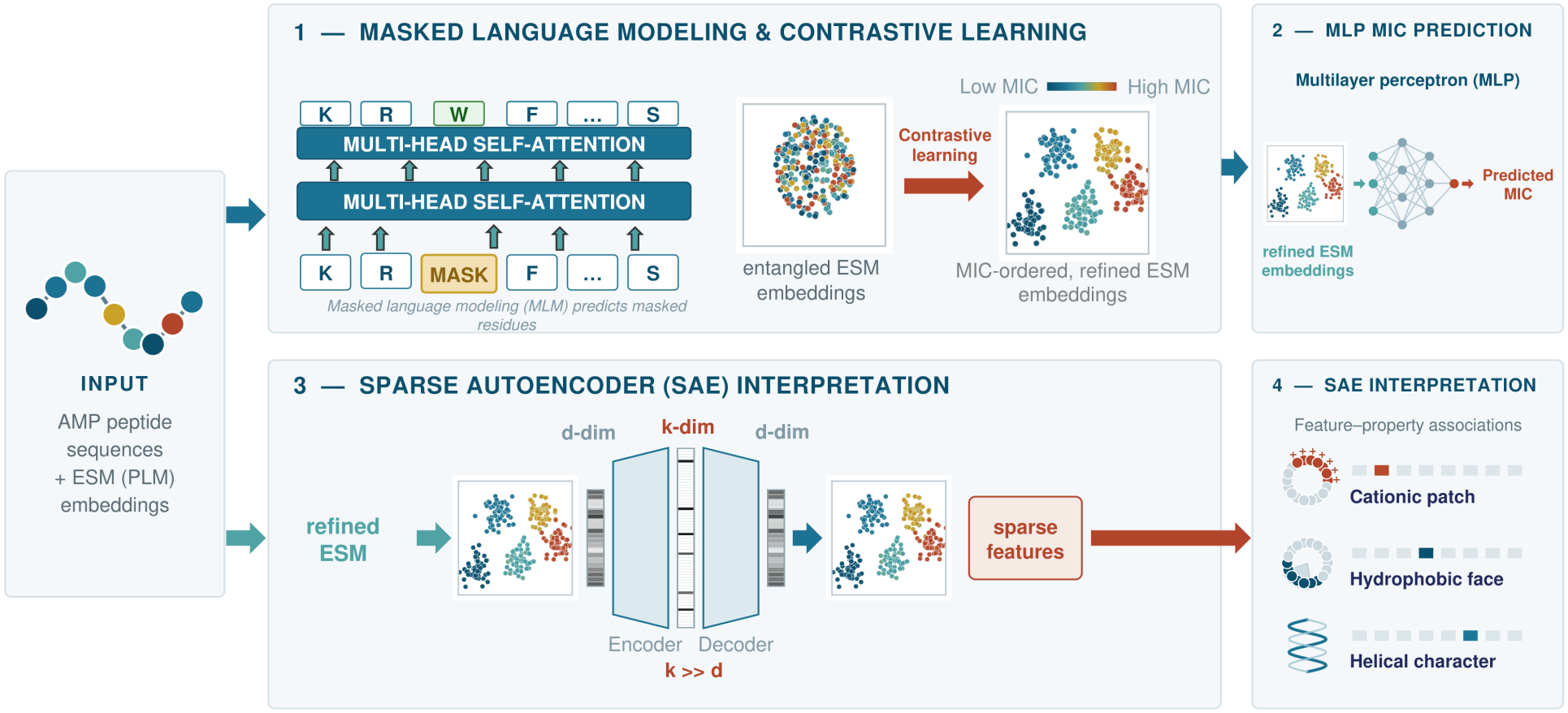
Overview of our interpretable framework for AMP MIC prediction. (1) Original ESM embeddings for AMPs are refined using joint contrastive regression and masked language modeling. (2) A multi-layer perceptron (MLP) is trained on each refined encoder’s embeddings to predict MIC; the encoder–MLP pair with the best prediction performance becomes our MIC predictor, and its refined embeddings are passed to step 3. (3) A sparse autoencoder (SAE) is trained on these embeddings to decompose them into a larger set of sparse, more interpretable features. (4) Finally, interpretable surrogate regression models are fitted on the SAE features to extract biological insights (motifs and physicochemical features) from the AMP representations.

**Figure 2:**
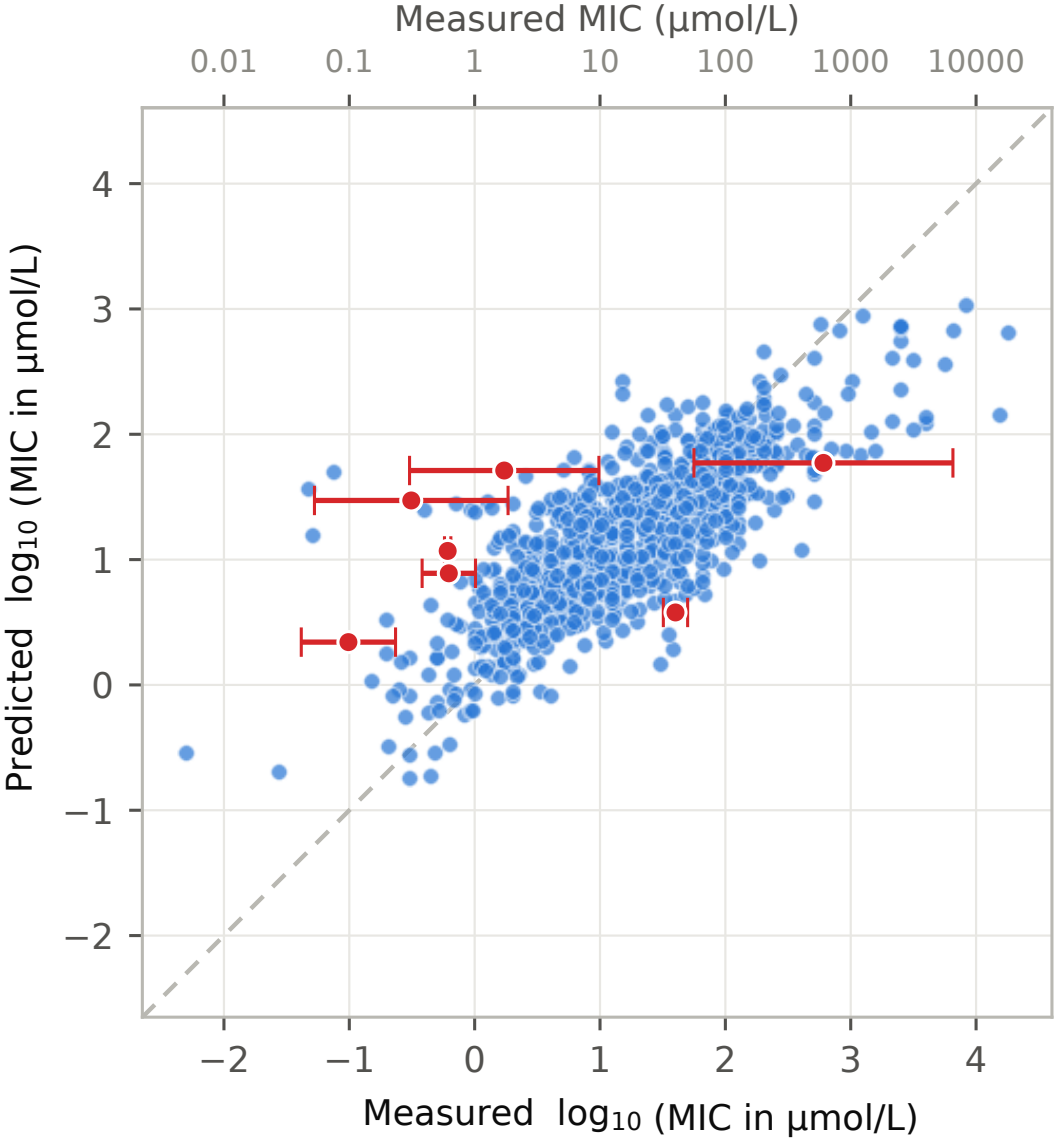
Measured versus predicted MIC values for the selected ESMC-300M model refined using joint contrastive regression and masked language modeling. Each point represents a peptide. The horizontal and vertical axes show measured and predicted log_10_(MIC in *μ*mol*/*L), respectively; the upper horizontal axis gives the corresponding measured MIC in *μ*mol*/*L. Horizontal bars give *±* 1 weighted standard deviation of log_10_(MIC) over each peptide’s replicate measurements, using the replicate weights of Datasets; for clarity they are shown only for peptides predicted more than tenfold off (|predicted *−* measured| *>* 1), and only 7 of these 46 peptides have replicate measurements that disagree. These seven peptides and their bars are drawn in red above the blue points. The dashed line indicates perfect agreement between measured and predicted MIC values (*y* = *x*). On the plotted log_10_ MIC scale, *R*^2^ = 0.6315, PCC = 0.7977, and RMSE = 0.4865.

The points furthest from the identity line sit at the two ends of the measured range, and the two ends fail for different reasons.

At the weak end, the model predicts peptides to be more potent than they measured. These peptides are inactive: their median measured MIC is 1,316 *μ*mol*/*L, against 16 *μ*mol*/*L across the test set. They are also barely characterized. Of the 20 most extreme, 95% were measured only once and 65% have censored observations (inequalities or ranges), against 54% and 33% for the test set as a whole. An observation reported as “MIC greater than the highest concentration tested” means that bacterial growth was still detectable at that concentration. The assay therefore establishes a lower bound on MIC, rather than an exact MIC. Our dataset substitutes that bound as a numerical label (Datasets), so the prediction error against this label does not measure error against an exactly known MIC.

At the potent end, the model predicts peptides to be weaker than they measured. These are the most active peptides in the dataset, with a median measured MIC of 0.66 *μ*mol*/*L, and they are longer than average (median 22 residues against 17). They have been measured more often than average, but the measurements do not agree: among peptides below 1 *μ*mol*/*L, 37% have replicate values that disagree, by a median of sixfold and in one case by 319-fold, against 15% and 3.4-fold for peptides weaker than 32 *μ*mol*/*L. Some of the error here is therefore uncertainty about the true value. The rest is the model’s, which does not capture what makes these peptides exceptionally potent. The horizontal bars in Figure 2 show this replicate spread for the worst-predicted peptides, those whose prediction is off by more than tenfold. Of these 46 peptides, only 7 were measured more than once with disagreeing values, For only one of them does the bar reach the prediction; for the other six the error is 2 to 50 times the replicate standard deviation. Measurement disagreement therefore explains few of the largest errors.

To visualize how joint contrastive regression and MLM refinement changes the sequence representations, we compare two-dimensional principal component analysis (PCA) projections of the ESMC-300M `[CLS]` embeddings before and after training (Figure 3). Before refinement, peptides with different MIC values show no clear activity-related organization in the displayed projection. After refinement, the embeddings form a curved distribution with a clearer progression in MIC: lower-MIC peptides are concentrated toward the left branch, whereas higher-MIC peptides occur predominantly toward the right branch. This qualitative pattern is consistent with the contrastive objective, which encourages the embedding geometry to reflect differences in antimicrobial activity. After refinement, PC1 alone explains 85.7% of the variance of the embeddings, and it is strongly correlated with MIC (Pearson |*r*| = 0.75 with log_10_ MIC, compared with |*r*| = 0.09 for PC1 of the original embeddings). PC1 explains such a large share of the variance because it reflects MIC: the contrastive objective spreads the peptides apart according to their differences in MIC, so the main direction of variation in the refined embeddings follows MIC. A similar behavior was reported previously for Rank-N-Contrast, whose learned representations were ordered continuously according to the regression target [18]. Because only two principal components are shown and the panels use different axis ranges, the plots illustrate activity-related organization rather than quantify separation in the full embedding space.

**Figure 3:**
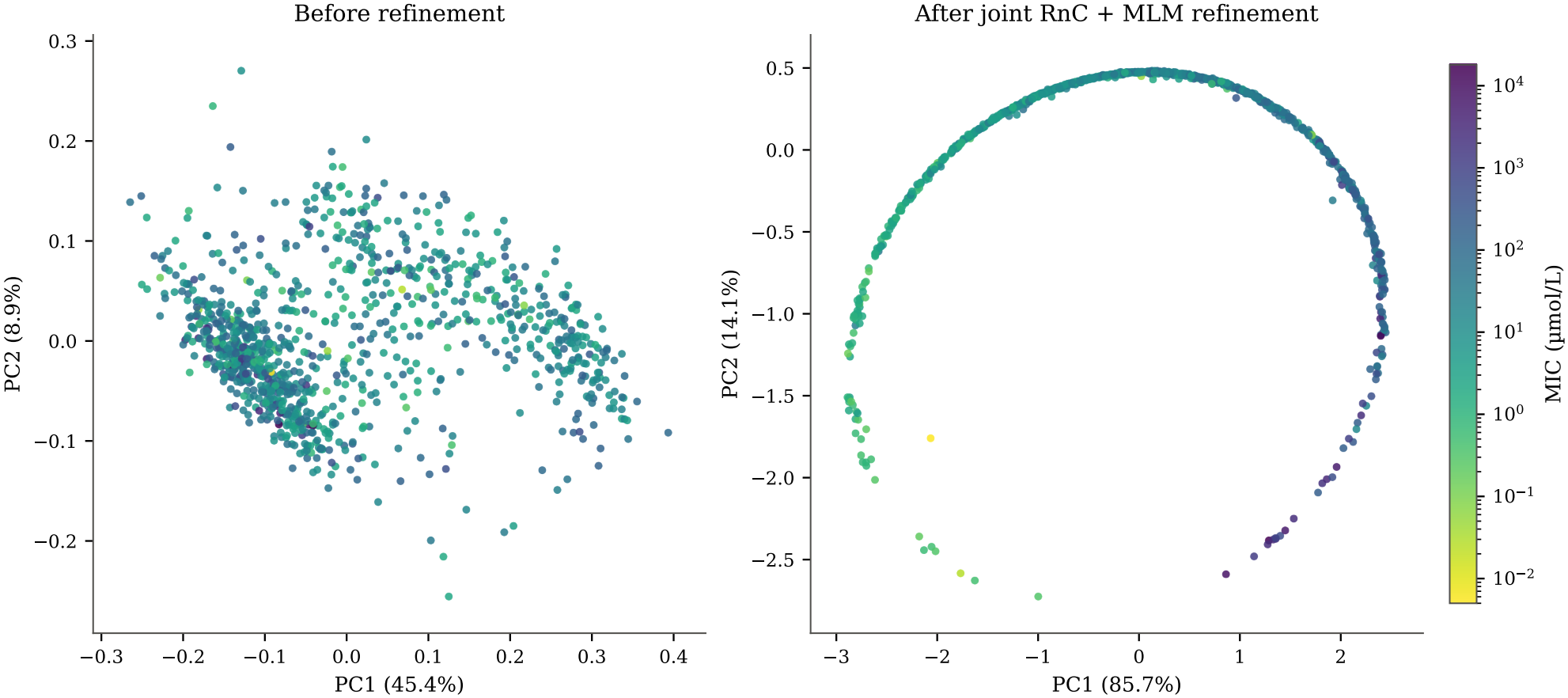
PCA projections of ESMC-300M [CLS] embeddings before (left) and after (right) joint contrastive regression and masked language modeling refinement. Each point represents a peptide; color denotes MIC in *μ*mol*/*L on the shared logarithmic color scale. PC1 and PC2 denote the first and second principal components. The refined embeddings show clearer activity-related ordering in this projection. Each panel is projected onto its own PCA basis, so the percentages in the axis labels give the share of that embedding set’s own variance and are not comparable across panels: the first two components capture 54.4% of the stock embeddings’ variance against 99.8% of the refined embeddings’. The two panels use different axis ranges.

We next use SAEs to investigate the sequence features represented within the refined embeddings.

### Interpretation of the trained ESM encoder with Sparse Autoencoders

Having selected the optimal encoder via joint contrastive and MLM refinement for our MIC prediction task (ESMC-300M with *α* = 0.1, *τ* = 1.0, and *η* = 10^*−*4^), we interpret the trained representations using SAEs. First, `[CLS]` embeddings are extracted from the uncensored data split. We then conduct a systematic hyperparameter sweep to train JumpReLU SAEs, fit surrogate regression models on the resulting latent features to evaluate explainability, and aggregate these insights to characterize the biological representations learned by ESM.

We trained 144 SAE configurations for 300,000 steps at a learning rate of 10^*−*4^. The sweep varied latent dimension *d*_SAE_ (7,680, 15,360, or 30,720), sparsity coefficient *λ∈* {10^*−*4^, 5 *×*10^*−*4^, 2 *×*10^*−*3^, 8 *×*10^*−*3^} , JumpReLU bandwidth *ϵ∈* {0.5, 1.0, 2.0, 4.0} , and initial threshold *θ∈* {0.01, 0.05, 0.2}. We selected the configuration using the criteria described in Methods. The chosen SAE has *d*_SAE_ = 7,680, *λ* = 10^*−*4^, *ϵ* = 0.5, and *θ* = 0.05.

On the test split, the selected SAE activates 222.6 features per peptide on average, and 7,585 of its 7,680 features activate for at least one peptide. Of these, 208 meet our MIC-association criterion; their surrogate models reproduce feature activation with a median correlation of 0.64. Table 5 displays selected SAE features from this set of 208. We clustered features by their test-set activation profiles, separately for positive and negative correlations with log_10_(MIC). In each direction, clustering yielded two groups: features active for many peptides (dense) and features active for fewer peptides (sparse). From each cluster, we display four features with strong MIC correlations, excluding nearly identical activation profiles. The full set of MIC-gated features appears in Supplementary Table S1.

**Table 5:**
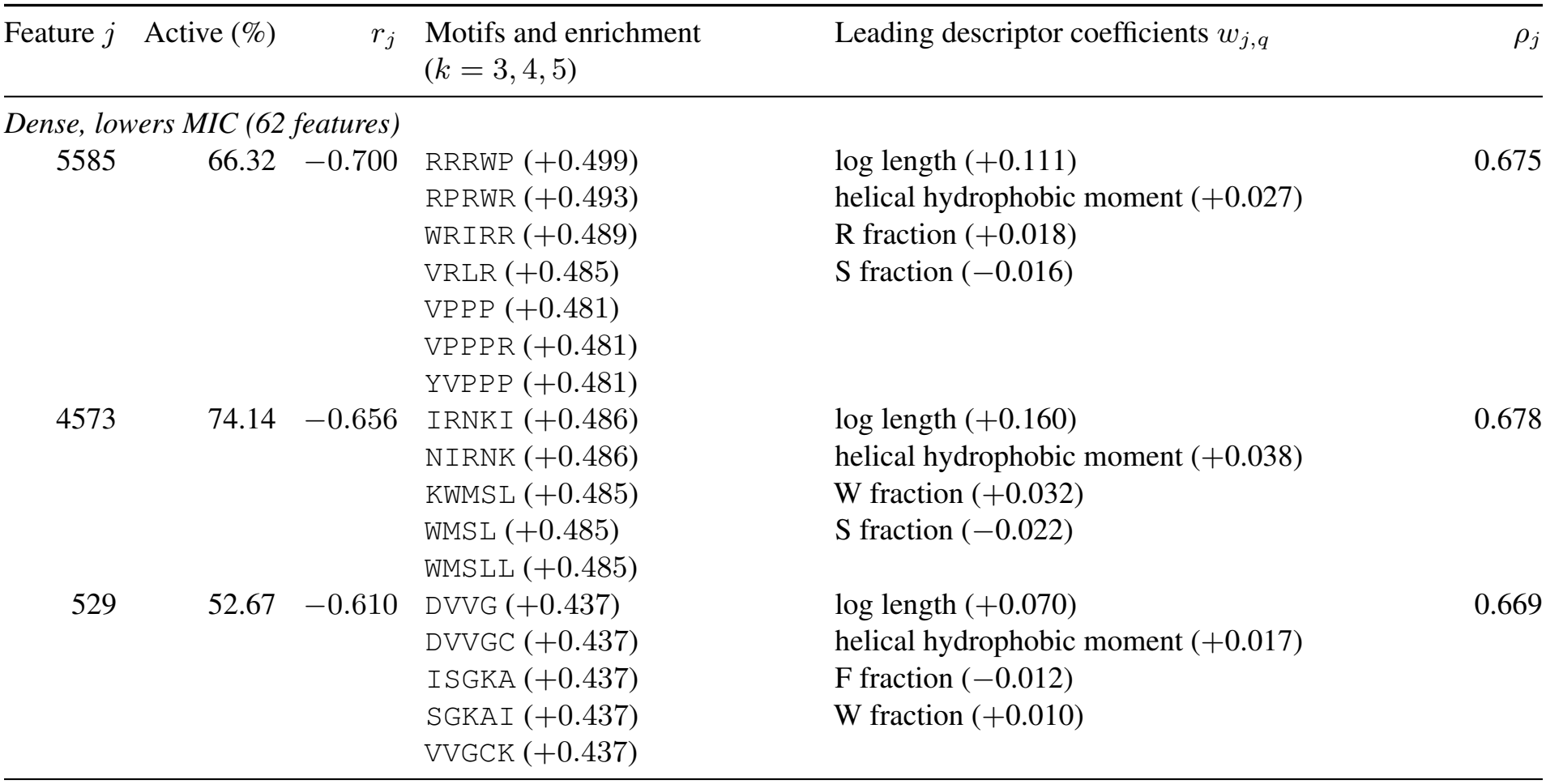
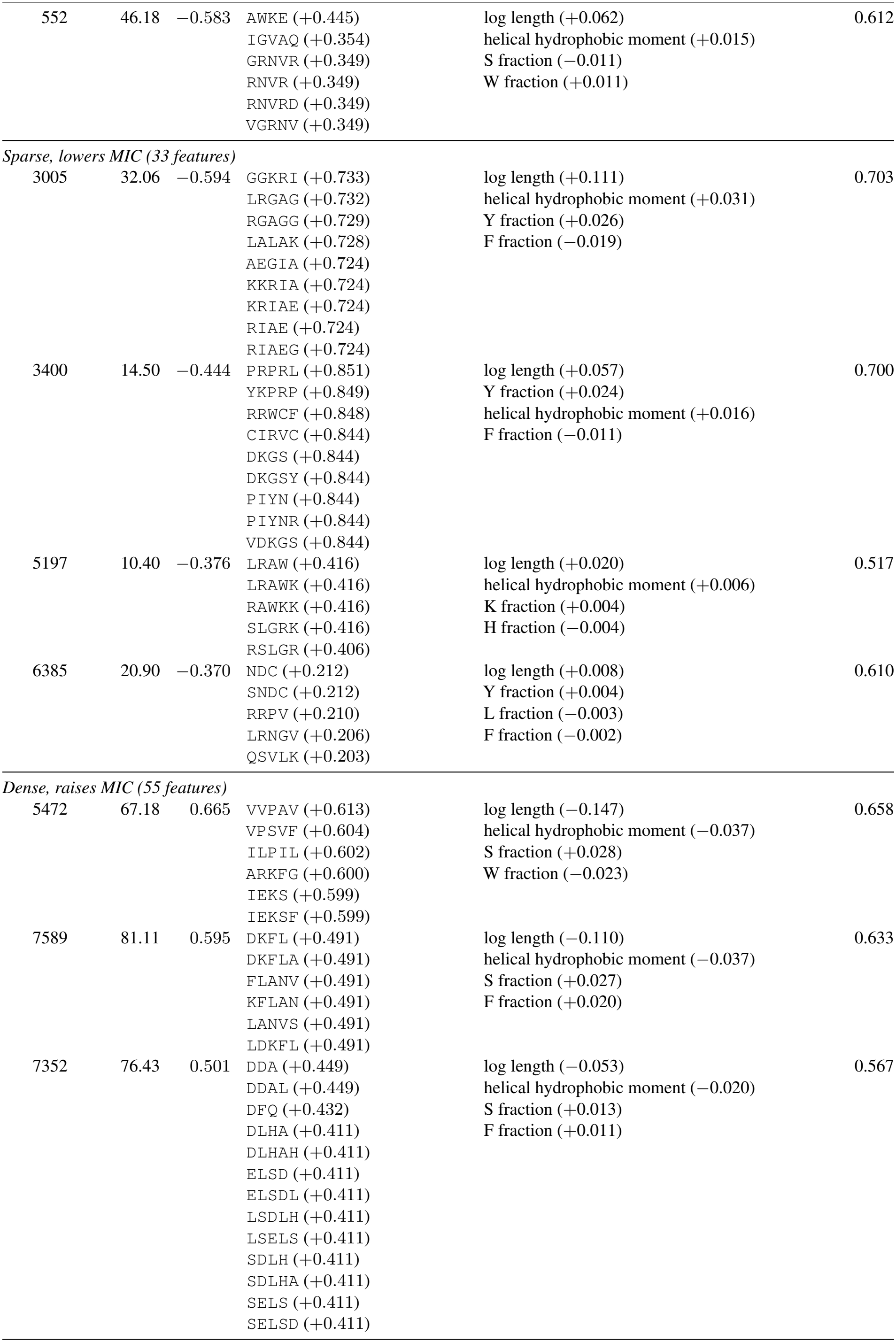
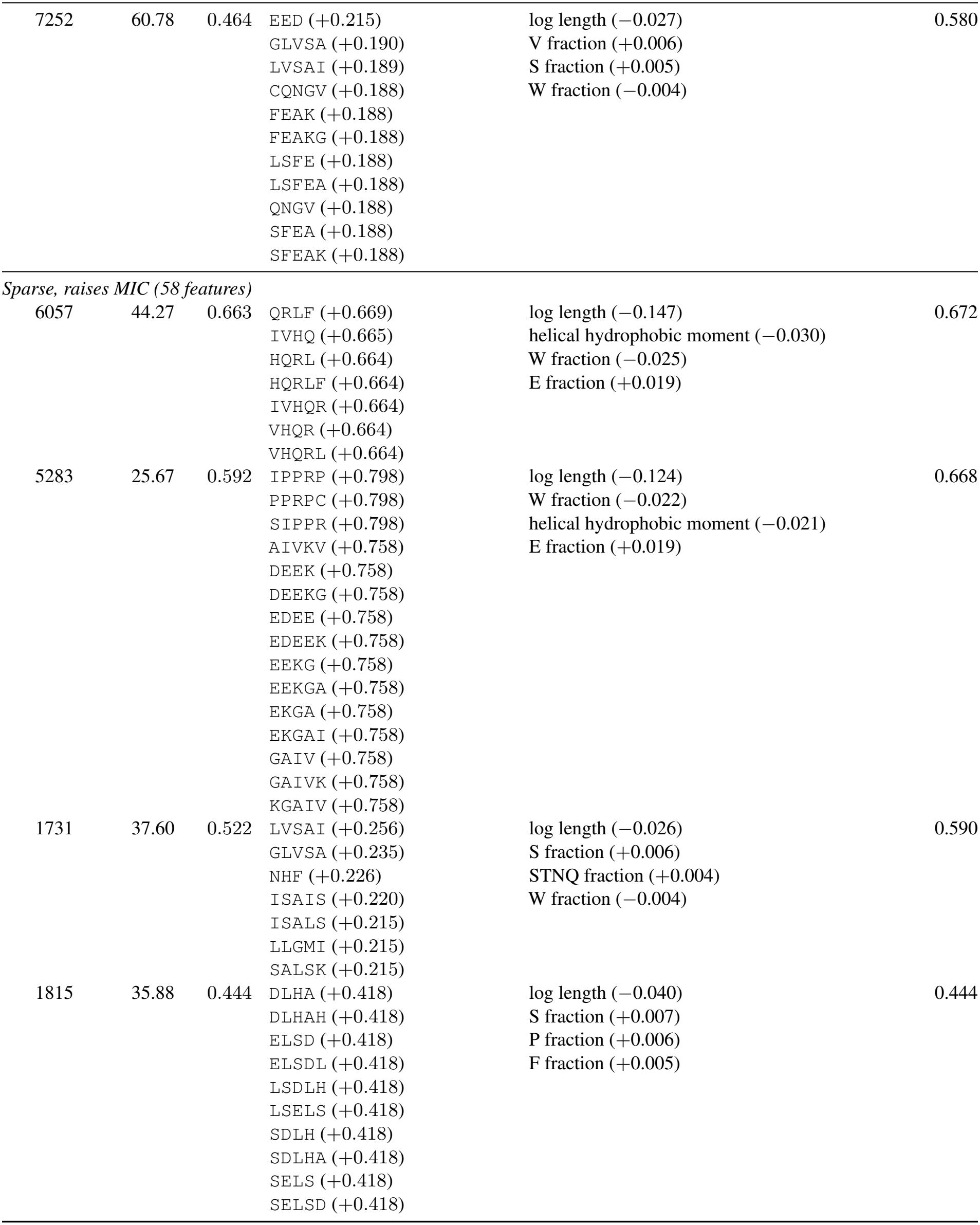
Representative SAE features associated with *E. coli* MIC. Four features with strong MIC correlations are shown from each dense/sparse group, after excluding near-duplicates. Groups were obtained by *k*-means clustering of test activation profiles separately for each MIC-correlation sign, with cluster counts chosen by silhouette score. Active (%) gives the percentage of test peptides with positive activation; *r*_*j*_ is the test correlation with log_10_(MIC). For each feature, all eligible motifs whose absolute enrichment across lengths 3, 4, and 5 is at least as large as the fifth-ranked score are displayed in descending order. Every fifth-place tie is included, so rows contain 5 to 15 motifs. The numbers in parentheses are signed enrichment scores calculated from training and validation sequences, shown to three decimal places; all displayed scores are positive here. The four leading fitted descriptor coefficients *w*_*j,q*_ are reported for each feature; the number in parentheses is the signed fitted coefficient, or predicted change in feature activation per one-standard-deviation increase in that descriptor. These are coefficients for feature activation, not MIC. *ρ*_*j*_ is the test correlation between predicted and observed activation.

| Feature *j* | Active (%) | *r*<sub>*j*</sub> | Motifs and enrichment<br>(*k* = 3, 4, 5) | Leading descriptor coefficients *w*<sub>*j,q*</sub> | *ρ*<sub>*j*</sub> |
|---|---|---|---|---|---|
| *Dense, lowers MIC (62 features)* |  |  |  |  |  |
| 5585 | 66.32 | −0.700 | RRRWP (+0.499)<br>RPRWR (+0.493)<br>WRIRR (+0.489)<br>VRLR (+0.485)<br>VPPP (+0.481)<br>VPPPR (+0.481)<br>YVPPP (+0.481) | log length (+0.111)<br>helical hydrophobic moment (+0.027)<br>R fraction (+0.018)<br>S fraction (−0.016) | 0.675 |
| 4573 | 74.14 | −0.656 | IRNKI (+0.486)<br>NIRNK (+0.486)<br>KWMSL (+0.485)<br>WMSL (+0.485)<br>WMSLL (+0.485) | log length (+0.160)<br>helical hydrophobic moment (+0.038)<br>W fraction (+0.032)<br>S fraction (−0.022) | 0.678 |
| 529 | 52.67 | −0.610 | DVVG (+0.437)<br>DVVGC (+0.437)<br>ISGKA (+0.437)<br>SGKAI (+0.437)<br>VVGCK (+0.437) | log length (+0.070)<br>helical hydrophobic moment (+0.017)<br>F fraction (−0.012)<br>W fraction (+0.010) | 0.669 |
| 552 | 46.18 | −0.583 | AWKE (+0.445)<br>IGVAQ (+0.354)<br>GRNVR (+0.349)<br>RNVR (+0.349)<br>RNVRD (+0.349)<br>VGRNV (+0.349) | log length (+0.062)<br>helical hydrophobic moment (+0.015)<br>S fraction (−0.011)<br>W fraction (+0.011) | 0.612 |
| *Sparse, lowers MIC (33 features)* |  |  |  |  |  |
| 3005 | 32.06 | −0.594 | GGKRI (+0.733)<br>LRGAG (+0.732)<br>RGAGG (+0.729)<br>LALAK (+0.728)<br>AEGIA (+0.724)<br>KKRIA (+0.724)<br>KRIAE (+0.724)<br>RIAE (+0.724)<br>RIAEG (+0.724) | log length (+0.111)<br>helical hydrophobic moment (+0.031)<br>Y fraction (+0.026)<br>F fraction (−0.019) | 0.703 |
| 3400 | 14.50 | −0.444 | PRPRL (+0.851)<br>YKPRP (+0.849)<br>RRWCF (+0.848)<br>CIRVC (+0.844)<br>DKGS (+0.844)<br>DKGSY (+0.844)<br>PIYN (+0.844)<br>PIYNR (+0.844)<br>VDKGS (+0.844) | log length (+0.057)<br>Y fraction (+0.024)<br>helical hydrophobic moment (+0.016)<br>F fraction (−0.011) | 0.700 |
| 5197 | 10.40 | −0.376 | LRAW (+0.416)<br>LRAWK (+0.416)<br>RAWKK (+0.416)<br>SLGRK (+0.416)<br>RSLGR (+0.406) | log length (+0.020)<br>helical hydrophobic moment (+0.006)<br>K fraction (+0.004)<br>H fraction (−0.004) | 0.517 |
| 6385 | 20.90 | −0.370 | NDC (+0.212)<br>SNDC (+0.212)<br>RRPV (+0.210)<br>LRNGV (+0.206)<br>QSVLK (+0.203) | log length (+0.008)<br>Y fraction (+0.004)<br>L fraction (−0.003)<br>F fraction (−0.002) | 0.610 |
| *Dense, raises MIC (55 features)* |  |  |  |  |  |
| 5472 | 67.18 | 0.665 | VVPAV (+0.613)<br>VPSVF (+0.604)<br>ILPIL (+0.602)<br>ARKFG (+0.600)<br>IEKS (+0.599)<br>IEKSF (+0.599) | log length (−0.147)<br>helical hydrophobic moment (−0.037)<br>S fraction (+0.028)<br>W fraction (−0.023) | 0.658 |
| 7589 | 81.11 | 0.595 | DKFL (+0.491)<br>DKFLA (+0.491)<br>FLANV (+0.491)<br>KFLAN (+0.491)<br>LANVS (+0.491)<br>LDKFL (+0.491) | log length (−0.110)<br>helical hydrophobic moment (−0.037)<br>S fraction (+0.027)<br>F fraction (+0.020) | 0.633 |
| 7352 | 76.43 | 0.501 | DDA (+0.449)<br>DDAL (+0.449)<br>DFQ (+0.432)<br>DLHA (+0.411)<br>DLHAH (+0.411)<br>ELSD (+0.411)<br>ELSDL (+0.411)<br>LSDLH (+0.411)<br>LSELS (+0.411)<br>SDLH (+0.411)<br>SDLHA (+0.411)<br>SELS (+0.411)<br>SELSD (+0.411) | log length (−0.053)<br>helical hydrophobic moment (−0.020)<br>S fraction (+0.013)<br>F fraction (+0.011) | 0.567 |
| 7252 | 60.78 | 0.464 | EED (+0.215)<br>GLVSA (+0.190)<br>LVSAI (+0.189)<br>CQNGV (+0.188)<br>FEAK (+0.188)<br>FEAKG (+0.188)<br>LSFE (+0.188)<br>LSFEA (+0.188)<br>QNGV (+0.188)<br>SFEA (+0.188)<br>SFEAK (+0.188) | log length (−0.027)<br>V fraction (+0.006)<br>S fraction (+0.005)<br>W fraction (−0.004) | 0.580 |
| *Sparse, raises MIC (58 features)* |  |  |  |  |  |
| 6057 | 44.27 | 0.663 | QRLF (+0.669)<br>IVHQ (+0.665)<br>HQRL (+0.664)<br>HQRLF (+0.664)<br>IVHQR (+0.664)<br>VHQR (+0.664)<br>VHQRL (+0.664) | log length (−0.147)<br>helical hydrophobic moment (−0.030)<br>W fraction (−0.025)<br>E fraction (+0.019) | 0.672 |
| 5283 | 25.67 | 0.592 | IPPRP (+0.798)<br>PPRPC (+0.798)<br>SIPPR (+0.798)<br>AIVKV (+0.758)<br>DEEK (+0.758)<br>DEEKG (+0.758)<br>EDEE (+0.758)<br>EDEEK (+0.758)<br>EEKG (+0.758)<br>EEKGA (+0.758)<br>EKGA (+0.758)<br>EKGAI (+0.758)<br>GAIV (+0.758)<br>GAIVK (+0.758)<br>KGAIV (+0.758) | log length (−0.124)<br>W fraction (−0.022)<br>helical hydrophobic moment (−0.021)<br>E fraction (+0.019) | 0.668 |
| 1731 | 37.60 | 0.522 | LVSAI (+0.256)<br>GLVSA (+0.235)<br>NHF (+0.226)<br>ISAIS (+0.220)<br>ISALS (+0.215)<br>LLGMI (+0.215)<br>SALSK (+0.215) | log length (−0.026)<br>S fraction (+0.006)<br>STNQ fraction (+0.004)<br>W fraction (−0.004) | 0.590 |
| 1815 | 35.88 | 0.444 | DLHA (+0.418)<br>DLHAH (+0.418)<br>ELSD (+0.418)<br>ELSDL (+0.418)<br>LSDLH (+0.418)<br>LSELS (+0.418)<br>SDLH (+0.418)<br>SDLHA (+0.418)<br>SELS (+0.418)<br>SELSD (+0.418) | log length (−0.040)<br>S fraction (+0.007)<br>P fraction (+0.006)<br>F fraction (+0.005) | 0.444 |

Table 5 identifies each SAE feature by its index *j*. Active (%) is the percentage of test sequences on which the feature is active (*a*_*j,i*_ *>* 0). The *r*_*j*_ column gives the Pearson correlation between feature *j*’s activation and log_10_(MIC) on the test sequences, as defined in Methods. A positive *r*_*j*_ means that higher activation is associated with higher MIC, whereas a negative *r*_*j*_ means that higher activation is associated with lower MIC. A motif with positive enrichment Enrichment_*j*_ (*m*) *>* 0 occurs in peptides with higher average activation of that feature. The remaining columns show the leading fitted descriptor coefficients *w*_*j,q*_ and the ensemble explainability *ρ*_*j*_ , the Pearson correlation between ensemble-predicted and observed feature activation on the test sequences.

The motifs shown for each feature in Table 5 include the five largest absolute enrichment scores and every motif tied with the fifth score among eligible 3-, 4-, and 5-residue motifs. All displayed motifs are positively enriched for these selected features, meaning that peptides containing them have higher average feature activation than the training and validation baseline. Several motifs overlap or occur in the same few peptides, so multiple entries need not represent independent sequence patterns. Among features whose higher activation accompanies lower MIC, `RRRWP`, `RPRWR`, and `VRLR` for feature 5585 contain multiple positively charged arginines; the first two also contain bulky tryptophan. `GGKRI` for feature 3005 and `LRAWK` for feature 5197 combine lysine or arginine with hydrophobic residues. For higher-MIC features, `DDA` and `DDAL` (feature 7352) and `EED` (7252) contain negatively charged aspartate or glutamate. This is a tendency among examples, not a rule: `NDC` (feature 6385) and `DVVGC` (529) also contain aspartate but are enriched for lower-MIC features.

Whole-peptide descriptors separate the two directions consistently. Log-transformed sequence length carries the largest absolute coefficient for every feature in Table 5, positive for all MIC-lowering and negative for all MIC-raising features; helical hydrophobic moment and tryptophan fraction follow the same sign wherever they appear among the leading descriptors, while serine and phenylalanine fractions take the opposite one. Much of the MIC-related signal captured by the SAE is therefore shared with peptide length.

Having interpreted individual SAE features using motifs and whole-peptide descriptors, we next combine these findings across the 208 MIC-gated features. This gives an overall picture of the biochemistry captured by the refined ESM encoder, SAE, and surrogate models. For each retained motif *m*, we calculate the pooled score *E*_*m*_ (Eq. (24)). Its sign indicates how the motif’s association with SAE features relates to peptide potency: *E*_*m*_ *<* 0 identifies motifs associated with lower MIC and greater potency, whereas *E*_*m*_ *>* 0 identifies motifs associated with higher MIC and lower potency.

We then calculate physicochemical descriptors for these motifs and compare the *E*_*m*_ *<* 0 and *E*_*m*_ *>* 0 groups in Table 6(a). Cohen’s *d*_*q*_ (Eq. (25)) measures the standardized difference for descriptor *q* between the two groups. A positive *d*_*q*_ means the descriptor is higher among motifs associated with lower MIC; a negative *d*_*q*_ means it is higher among motifs associated with higher MIC. A larger |*d*_*q*_| indicates a clearer difference, while a value near zero means that the descriptor separates the two motif groups only weakly.

**Table 6:**
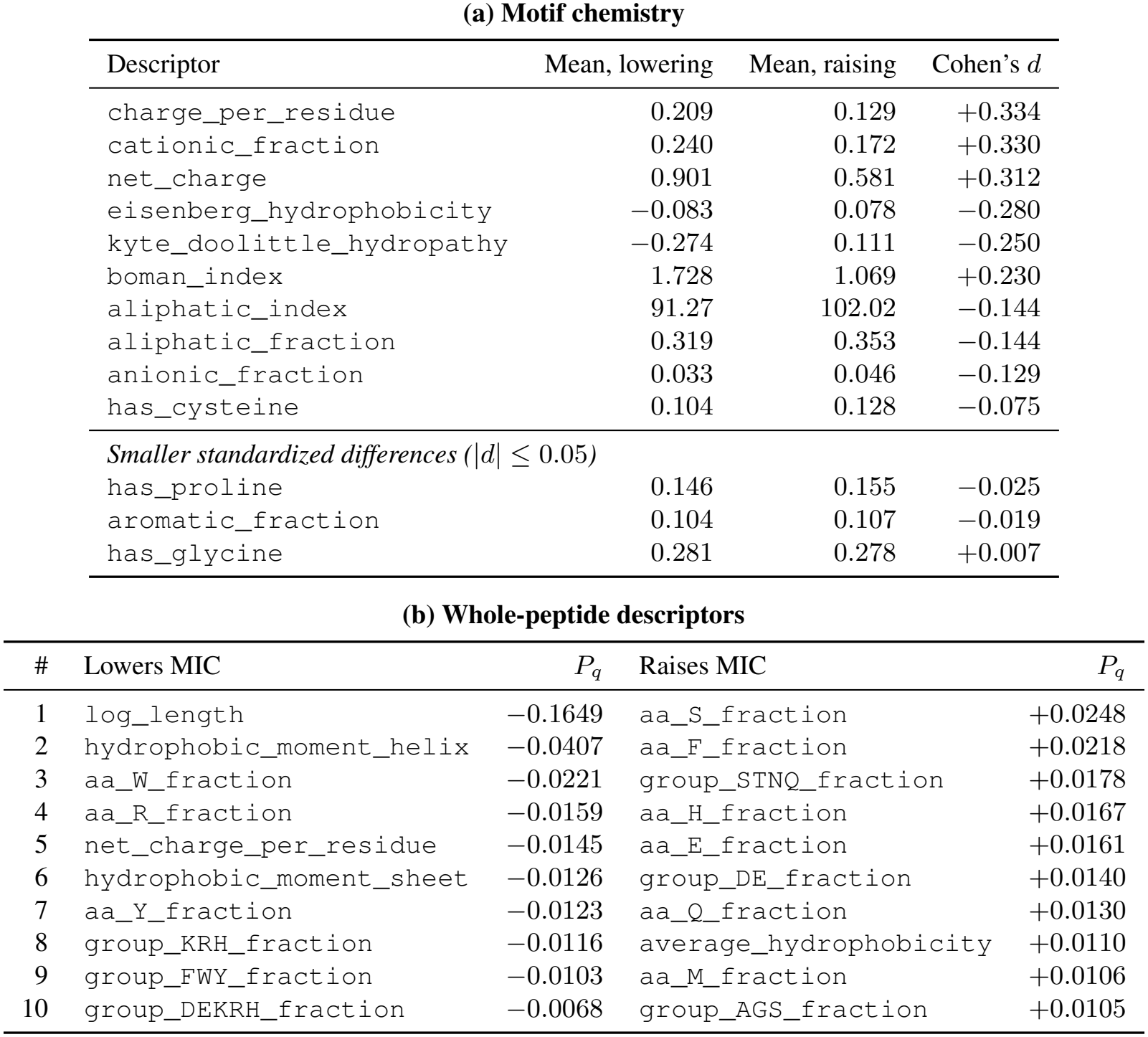
Physicochemical descriptors at the motif and whole-sequence levels across the 208 selected SAE features. (a). Motif-level descriptors compared between 12,695 motifs with *E*_*m*_ *<* 0 (associated with lower MIC and higher potency) and 4,546 motifs with *E*_*m*_ *>* 0 (associated with higher MIC and lower potency). A larger positive Cohen’s *d*_*q*_ means that higher values of descriptor *q* are more characteristic of the higher-potency motif group; a more negative *d*_*q*_ means that lower values are more characteristic of that group. Values near zero indicate little difference between the groups. **(b)** Whole-sequence descriptors ranked by their pooled score *P*_*q*_. A more negative *P*_*q*_ indicates a stronger association of higher descriptor values with greater peptide potency (lower MIC); a larger positive *P*_*q*_ indicates a stronger association of higher values with lower potency (higher MIC). Values near zero indicate a weak pooled association. *P*_*q*_ is expressed in log_10_(MIC) units per standard deviation of the descriptor. The top ten descriptors in each direction are shown. Calculation details are in Methods.

| **(a) Motif chemistry** |  |  |  |  |
| Descriptor | Mean, lowering | Mean, raising | Cohen’s *d* |  |
|---|---|---|---|---|
| charge_per_residue | 0.209 | 0.129 | +0.334 |  |
| cationic_fraction | 0.240 | 0.172 | +0.330 |  |
| net_charge | 0.901 | 0.581 | +0.312 |  |
| eisenberg_hydrophobicity | −0.083 | 0.078 | −0.280 |  |
| kyte_doolittle_hydropathy | −0.274 | 0.111 | −0.250 |  |
| boman_index | 1.728 | 1.069 | +0.230 |  |
| aliphatic_index | 91.27 | 102.02 | −0.144 |  |
| aliphatic_fraction | 0.319 | 0.353 | −0.144 |  |
| anionic_fraction | 0.033 | 0.046 | −0.129 |  |
| has_cysteine | 0.104 | 0.128 | −0.075 |  |
| *Smaller standardized differences (*\|*d*\| ≤ 0.05*)* |  |  |  |  |
| has_proline | 0.146 | 0.155 | −0.025 |  |
| aromatic_fraction | 0.104 | 0.107 | −0.019 |  |
| has_glycine | 0.281 | 0.278 | +0.007 |  |
| **(b) Whole-peptide descriptors** |  |  |  |  |
| # | Lowers MIC | *P*<sub>*q*</sub> | Raises MIC | *P*<sub>*q*</sub> |
| 1 | log_length | −0.1649 | aa_S_fraction | +0.0248 |
| 2 | hydrophobic_moment_helix | −0.0407 | aa_F_fraction | +0.0218 |
| 3 | aa_W_fraction | −0.0221 | group_STNQ_fraction | +0.0178 |
| 4 | aa_R_fraction | −0.0159 | aa_H_fraction | +0.0167 |
| 5 | net_charge_per_residue | −0.0145 | aa_E_fraction | +0.0161 |
| 6 | hydrophobic_moment_sheet | −0.0126 | group_DE_fraction | +0.0140 |
| 7 | aa_Y_fraction | −0.0123 | aa_Q_fraction | +0.0130 |
| 8 | group_KRH_fraction | −0.0116 | average_hydrophobicity | +0.0110 |
| 9 | group_FWY_fraction | −0.0103 | aa_M_fraction | +0.0106 |
| 10 | group_DEKRH_fraction | −0.0068 | group_AGS_fraction | +0.0105 |

At the whole-sequence level, we combine the fitted physicochemical descriptor coefficients from the surrogate models into the pooled score *P*_*q*_ (Eq. (27)). A negative *P*_*q*_ means that higher values of descriptor *q* are associated overall with lower MIC, whereas a positive *P*_*q*_ means they are associated with higher MIC. Table 6(b) shows the leading descriptors in each direction. Together, the motif and whole-sequence analyses summarize the biochemical patterns represented by the model pipeline.

In Table 6(a), motifs associated with lower MIC have higher net charge, charge per residue, cationic fraction, and Boman index than motifs associated with higher MIC. They also have lower average hydrophobicity and a lower fraction of negatively charged residues. The largest standardized differences are about 0.3; glycine, proline, and aromatic content show little separation between the motif groups.

In Table 6(b), greater peptide length has the strongest pooled association with lower MIC. A larger helical hydrophobic moment, more tryptophan and arginine, and greater positive charge also appear on the lower-MIC side. Higher serine, phenylalanine, polar STNQ, histidine, and acidic-residue fractions appear on the higher-MIC side.

These motif-level and whole-sequence patterns are consistent with established AMP biochemistry [29]. Their recovery across the pooled features shows that the refined ESM, SAE, and surrogate-model pipeline captures several known biochemical patterns associated with antimicrobial potency.

## Discussion and Conclusions

In this work, we developed a regression model that predicts the antimicrobial potency of peptides against *E. coli*. We first refined the pretrained ESMC protein language model [13] with contrastive regression, so that the final MIC predictor could be kept as simple as possible. This refinement, combined with a masked language modeling term that preserves sequence knowledge, gave the best predictions in this study: a simple MLP on the refined ESMC-300M embeddings reached *R*^2^ = 0.632 on held-out peptides, compared with 0.566 for the best fully fine-tuned model, trained as in a previous study [15], and 0.538 for the best frozen model. After refinement, the embeddings are arranged mainly along a single direction that tracks potency, which was not the case for the original embeddings.

To interpret the refined embeddings, we used SAEs to map them into a higher-dimensional latent space in which only a small fraction of features is active for each peptide. This sparsity makes it possible to ask what each feature corresponds to biologically. We developed a systematic method to answer this question by fitting surrogate regression models that predict each feature’s activation from the motifs and physicochemical descriptors of a peptide. These models identify the motifs and physicochemical descriptors that best explain each SAE feature. We also correlated each SAE feature with MIC to assess its relevance to antimicrobial activity. Of the 7,585 active SAE features, 208 are clearly related to MIC, and our surrogate regression models explain them moderately well: the median correlation between the predicted and actual feature activations on the test peptides is 0.64. In this way, we identified the motifs and physicochemical characteristics that are encoded in the embeddings. Finally, we grouped the features into those associated with lower MIC and those associated with higher MIC to interpret the biochemical associations represented by the SAE features. The picture that emerges is a familiar one in AMP biology. Peptides that are longer, more cationic and more amphipathic, and richer in arginine and tryptophan, are predicted to be more potent, whereas acidic, polar and serine-rich compositions are associated with weaker activity. This is the chemistry of membrane-active cationic peptides [29]. The model was trained on peptide sequences and MIC measurements without being explicitly given these biochemical rules; the agreement with known AMP chemistry suggests that its learned features capture biologically meaningful associations.

While the MIC regression model and SAE interpretation reveal useful associations, several limitations should be noted. The MIC labels are compiled from many laboratories, and replicate measurements of the same peptide often disagree. In addition, many weak AMPs carry only a lower bound on MIC: their true MIC exceeds the reported bound. Measurement variability and censoring limit the accuracy that any model can attain. The ESMC model was also refined using MIC measurements for a single species only. Peptide length is strongly associated with both MIC and many SAE features, so part of what the features capture is shared with length. This may be partly because AMPs are much shorter than the proteins on which ESMC was pretrained. Finally, the MIC-gated features are partly redundant, because selecting features by their correlation with MIC favors features aligned with the same potency direction; pooling summarizes these correlated associations and does not make them independent evidence. The test partition was also used to select the SAE configuration and MIC-gated features, so the reported explainability is a descriptive selection result rather than an independent confirmation of that selection.

These results suggest two directions for future work. First, the approach can be extended to refine the embeddings so that they reflect MIC across multiple bacterial species, not only *E. coli*. Second, the interpretable features identified here can be tested directly in experiments, by synthesizing peptides that vary the highlighted motifs and descriptors and measuring their MIC.

## Code Availability

The code is available at https://github.com/mondalkinjal/AMP-MIC-Prediction.

## Acknowledgments

This work was supported in part by NIH grant R35GM161807. K.M. acknowledges NIST for funding support. The authors acknowledge the UMD high-performance computing resource Zaratan (hpcc.umd.edu) which was made available for conducting the research reported in this paper. K.M. thanks Mihaela Mihailescu for initiating many of the discussions about antimicrobial peptide motifs and physicochemical properties that informed the explainable SI analysis in this paper.

## Disclaimer

Certain commercial equipment, instruments, software, or materials are identified in this paper in order to specify the experimental procedure adequately. Such identification is not intended to imply recommendation or endorsement of any product or service by the National Institute of Standards and Technology, nor is it intended to imply that the materials or equipment identified are necessarily the best available for the purpose.

